# Bucky ball directly binds Zebrafish *nanos3* mRNA

**DOI:** 10.64898/2026.12.28.770867

**Authors:** Hazem Khalifa, Roland Dosch, Ernst A. Wimmer, Rolando Rivera-Pomar

## Abstract

In many vertebrates, germ cells are specified upon receiving cytoplasmic determinants, termed germ plasm (Gp). In zebrafish, the Bucky ball (Buc) protein organizes Gp assembly during oogenesis and induces germ cell formation during early embryogenesis. However, the molecular mechanism, by which Buc performs its functions, is still unknown. Here, we show that Buc interacts specifically with zebrafish *nanos3* mRNA both in a cell-free system as well as *in vivo*. Our results demonstrate that Buc acts as an RNA-binding protein.

## Introduction

Germ cells are the first cells to be specified during embryonic development. For specifying their germ cells, many animals utilize specific cytoplasmic determinants, called germ plasm (Gp) [1]. Gp is maternally deposited in the developing oocytes as a phase-separated liquid-like structure [2–6]. Upon fertilization and during the first embryonic divisions, Gp is exclusively maintained by the future germ cells [7,8]. Gp is mainly composed of ribonucleoprotein granules required for early embryonic development [9]. The proper and uninterrupted assembly of Gp during oogenesis is essential not only for developing functional germ cells, but also for oocyte competence and embryonic survival.

Among the most important Gp components are *nanos* (*nos*) transcripts, which are highly conserved in all metazoans, from sponge up to humans. Depending on the species, animal genomes have up to four *nos* genes [10]. All *nos* genes encode for RNA-binding proteins (RBPs) with a typical CCHC-type zinc finger domain [11–13]. Nos proteins are essential for proper germ cell migration and survival, as well as for maintaining oocyte reservoir in the ovary. They perform their function in germ cell development via targeting somatic gene transcripts and promoting their translational repression and their germ cell-specific degradation [14].

In zebrafish, the action of Gp assembly is controlled by the germ plasm organizer protein, Bucky ball (Buc) [15]. Buc is conserved in most vertebrates and its role in germ cell development was studied in different animals, *e*.*g. Xenopus* and chicken [16–18]. Although Buc is believed to target and utilize Gp components leading to their assembly into Gp during oogenesis, the biochemical mechanism, by which Buc performs its function, is still unclear. Moreover, its 3D structure is unknown and its amino acid sequence shows no homology to known functional domains. Buc is an intrinsically disordered protein (IDP), which was found to form predicted Prion-like domains [17]. IDPs are known to change their conformation upon binding to specific partners to form phase-separated liquid-like structures [2]. Many studies detected interactions between Buc and other proteins, *e*.*g*. Hermes, Tdrd6a and Vasa [19–21]. Buc has been further shown to be an activator for the Vasa RNA-helicase activity [21]. However, it was always ambiguous, whether such protein-protein interactions are the scaffold, by which Buc utilizes Gp mRNAs, or whether it directly binds Gp mRNAs without intermediate molecules.

In this study, we investigated the potential interaction between Buc and the most known Gp mRNA in zebrafish, *nos3* mRNA. Using an electrophoretic mobility shift assay (EMSA), we show that Buc directly binds *nos3* mRNA in a cell-free system. Interestingly, we found that Buc binds independently of the 3′UTR of *nos3* mRNA. Using co-immunoprecipitation (Co-IP) in zebrafish embryos, we also detected the interaction between Buc and *nos3* mRNA *in vivo*. These results introduce Buc as a novel RBP.

## Materials and Methods

### Zebrafish handling and maintenance

Zebrafish (*Danio rerio*) AB*TLF line (wild-type) was used as a model animal. Fish were maintained and fed according to the standard protocol [22] in accordance with the regulations from Georg-August University, Göttingen, Germany.

### Microinjection

Capped sense mRNAs were synthesized and purified. Injection solutions (0.25 μM of each specific RNA, 0.05% phenol red (P0290; Sigma-Aldrich, Hannover, Germany), 0.1 M KCl) were prepared. Injection was performed as previously described [15] using a Pneumatic Pico Pump injecting device (PV820; World Precision Instruments, Sarasota, USA). One-cell stage embryos were injected each with 2 nL of the injection solution. Injected embryos were incubated in 1× E3 medium at 28 °C until reaching the desired developmental stage.

### Live-cell imaging

Embryos were mounted in petri dishes filled with 1× E3 medium and imaged using SteREO Lumar.V12 microscope (Carl Zeiss Microscopy, Jena, Germany). Images were processed using AxioVision Rel. 4.8 software (Carl Zeiss Microscopy).

### Dechorionation

Embryos were enzymatically dechorionated using pronase E (P8811; Sigma-Aldrich) to a final concentration 3 mg/mL in 1× E3 medium. After 5 min incubation, floating chorions were decanted and embryos were washed 5 times with 1× E3 medium.

### Deyolking

To remove most yolk granules [23], 1 mL of ½ Ginzburg Fish Ringer deyolking buffer (55 mM NaCl, 1.8 mM KCl, 1.25 mM NaHCO3, 2.7 mM CaCl_2_) was added to dechorionated embryos. Embryos were pipetted once using a 200 μL pipette tip and released again gently to remove the yolk sac without disrupting the yolk granules. Embryos were shaken for 5 min at 1100 rpm at 4 °C to dissolve the yolk. Embryonic cells were pelleted at 300 × *g* for 30 sec at 4 °C, supernatant was discarded, and cell pellets were re-suspended in 1 mL Rinsing Buffer (110 mM NaCl, 3.5 mM KCl, 2.7 mM CaCl_2_, 10 mM Tris-HCl; pH 8.5) and shaken again for 2 min at 1100 rpm at 4 °C. Cells were pelleted at 300 × *g* for 30 sec at 4 °C and supernatant was discarded.

### Preparation of embryo lysates

Embryonic cells were re-suspended in 200 μL ice-cold Embryonic Lysis Buffer (ELB) (50 mM Tris-HCl; pH 7.5, 150 mM NaCl, 0.5% Triton-X, 0.5% Na deoxycholate, 1% NP-40) supplemented with 1× cOmplete EDTA-free proteinase inhibitor cocktail (11873580001; Roche, Mannheim, Germany) and 100 U/mL RiboLock RNase inhibitor (Thermo Scientific, Wilmington, USA). Cells were lysed on ice using a glass-glass homogenizer (20 times), sonicated in ice-water bath for 20 sec using a Sonorex SUPER Ultrasonic (RK 52 H; BANDELIN, Berlin, Germany) and centrifuged at 16,000 × *g* for 10 min at 4 °C. Supernatant was collected and adjusted to 0.5 mL by adding ice-cold complete ELB.

### Co-IP

25 μL GFP-Trap Magnetic Agarose beads (gtma; ChromoTek, Planegg-Martinsried, Germany) were washed 3 times with 0.5 mL ice-cold Dilution Buffer (20 mM Tris-HCl; pH 7.5, 150 mM NaCl, 1 mM EDTA). 20% of the embryonic lysate were kept aside as input and the remaining portion was incubated with the equilibrated beads on a rotation wheel at 4 °C for 2 hr. Supernatant was discarded and the beads were washed twice in 0.5 mL ice-cold Potassium Wash Buffer (50 mM Tris-HCl; pH 7.5, 150 mM KCl, 1 mM EDTA, 0.1% SDS, 0.5% Na-deoxycholate, 1% NP-40) supplemented with 1× cOmplete EDTA-free proteinase inhibitor cocktail and 100 U/mL RiboLock RNase inhibitor. Beads were collected, resuspended in 1 mL TRIzol™ reagent (15596026; Thermo Scientific), homogenized by pipetting up and down, vortexed for 30 sec and incubated for 5 min at room temperature (RT).

### RNA extraction

Co-IP samples in TRIzol™ reagent were treated with 200 μL chloroform, vortexed for 30 sec and incubated for 5 min at RT. Samples were centrifuged for 10 min at 16,000 × *g* at 4 °C and the upper aqueous phase was transferred into new tubes. 10 μg RNase-free glycogen (R0551; Thermo Scientific) was added as a carrier to the aqueous phase. 0.5 mL isopropanol was added, vortexed well and incubated for 10 min at RT. Samples were centrifuged for 10 min at 16,000 × *g* at 4 °C. Supernatant was discarded, 1 mL 70% ethanol was added to the RNA pellet and vortexed well. Samples were centrifuged for 5 min at 7500 × *g* at 4 °C, supernatant was discarded and pellets were centrifuged again to remove the residual ethanol. RNA was allowed to dry at RT for 5 min, resuspended in 16.5 μL RNase-free H_2_O and incubated at 55 °C for 10 min with intermittent shaking. RNA samples were treated with TURBO™ DNase (AM2238; Thermo Scientific) according to the manufacturer instructions. RNA was extracted again by Phenol/Chloroform/IAA (AM9730; Ambion, Austin, USA) and kept in -80 °C.

### Reverse transcription

Extracted RNA was used as a template to generate cDNA by SuperScript™ II Reverse Transcriptase (18064; Thermo Scientific) according to the manufacturer instructions. Random Hexamer Primer (SO142; Thermo Scientific) was used in the reaction mixture.

### qPCR

For each target transcript, amplification primers were designed for optimal annealing at 63 °C and producing amplicons of 80–250 bp. cDNAs were used as templates for amplification by 5x HOT FIREPol EvaGreen qPCR Mix Plus (08-24-00020; Solis BioDyne, Tartu, Estonia) according to the manufacturer’s instructions, using a C1000™ Thermal Cycler with CFX96 Touch™ Real-Time System (Bio-Rad, Munich, Germany). qPCR results were afterwards analyzed by the CFX Manager™ 3.1 software (Bio-Rad) to obtain the Ct values. For each target, the reaction was run in 3 technical replicates for 3 biological replicates. Fold retainment was calculated using the ΔΔCt method.

### Recombinant protein expression and purification

BL21(DE3) pre-cultures were made by inoculating 10 mL LB medium aliquots (supplemented with 50 μg/mL of the corresponding antibiotic) with single colonies from the transformation plates. Pre-cultures were incubated overnight in a horizontal shaker at 220 rpm at 37 °C. 1 mL of each pre-culture was used to inoculate 1 L LB medium (supplemented with 50 μg/mL of the corresponding antibiotic). Cultures were incubated at 220 rpm at 37 °C for 2 hr, before measuring the OD600 by the NanoDrop 2000c Spectrophotometer (Thermo Scientific). At OD600 between 0.5 and 0.8, the culture flasks were placed on ice for 10 min and 1 mL of each culture was kept aside on ice as (-IPTG) control. IPTG was added to each culture to a final concentration of 0.5 mM and the cultures were incubated at 220 rpm at 16 °C (10 °C for ArcticExpress cultures) overnight. After incubation, cultures were centrifuged for 20 min at 4180 × *g* at 4 °C. Supernatant was discarded and the cell pellets were resuspended in ice-cold 1× PBS, centrifuged for 30 min at 4180 × *g* at 4 °C. Supernatant was discarded and Cell pellets were resuspended in ice-cold Bacterial Lysis Buffer (BLB) (50 mM Tris-HCl; pH 7.8, 100 mM NaCl, 5% glycerol, 2 mM MgCl_2_; pH 8) supplemented with 1× cOmplete EDTA-free proteinase inhibitor cocktail. Cells were mechanically disrupted using LM10 Microfluidizer (Microfluidics™, Westwood, Massachusetts, USA). Clear lysates were ultracentrifuged at 30,000 × *g* and 4 °C for 30 min. Ni^2+^-chelate affinity chromatography was performed by loading each clear lysate to a HisTrap FF Crude 1 mL column (11000458; Cytiva, Uppsala, Sweden), pre-equilibrated with BLB, using ÄKTAprime plus chromatography system (11001313; Cytiva). After loading the sample, column was first washed with 25 mL Binding Buffer (500 mM NaCl, 50 mM NaH_2_PO_4_; pH 8), then with 25 mL Wash Buffer (500 mM NaCl, 50 mM NaH_2_PO_4_, 20 mM imidazole; pH 8). Immobilized proteins were eluted with 15 mL Elution Buffer (500 mM NaCl, 50 mM NaH_2_PO_4_, 250 mM imidazole; pH 8).

### Labelled RNA synthesis

For EMSA, 32P-labeled RNAs were synthesized. The *in vitro* transcription reaction was performed with MEGAscript™ T7 Transcription Kit (AM1333; Thermo Scientific) according to the manufacturer’s protocol, using [α-32P]UTP (3000 Ci/mmol 10 mCi/mL; PerkinElmer, Rodgau, Germany). PCR products containing the T7 binding site were used as templates. The labelled RNA was ethanol-precipitated, dissolved in 25 μL RNA-Binding Buffer (RBB) (25 mM Hepes-KOH pH 7.4, 100 mM KCl, 1 mM DTT, 0.1% Tween-20, 10% Glycerol, 1% Heparin, 5% *E. coli* tRNA, 400 U/mL RiboLock RNase inhibitor), and directly used for EMSA. The same reaction was performed to produce unlabeled RNAs used for the competition experiments.

### EMSA

Recombinant proteins were used for binding labelled RNAs via EMSA as previously described [24]. The binding reactions were done in 15 μL final volume containing 1–2 μL of the labelled RNA and 0–5 μL of the protein in RBB. For the competition experiments, 5 μL unlabeled RNA were also added to the binding reactions. The reactions were incubated at RT for 5 min and the complexes were separated by electrophoresis in 20 cm long gels (5% acrylamide:bisacrylamide 37.5:1, 0.5× TBE). Samples were loaded on already running gels at 50 V (2.5 V/cm). After loading, voltage was increased to 200 V (10 V/cm) and gels were let to run for 2 hr. Gels were fixed in (5% Acetic acid, 10% methanol) for 5 min, transferred to filter paper and dried on a Gel Dryer 583 (Bio-Rad) at 70 °C for 1 hr. Gels were exposed for 12–16 hr and scanned in Typhoon™ phosphorimager (Amersham Bioscience, Amersham, UK).

### Database and genome libraries

Genomic sequences, transcript variants, and gene annotations for zebrafish were retrieved from the Ensembl database (Release 108, October 2022; GRCz11 genome assembly) [25] and the Zebrafish Information Network (ZFIN, http://zfin.org, accessed December 2022) [26].

### *In silico* cloning and sequence alignments

Either SnapGene version 6.2 or Geneious Prime version 2023.0.1 was used for designing our clonings and for aligning the sequenced clones.

### *In silico* structural analysis

The 3D structural model of Buc was analyzed using the computationally predicted model (Model ID: AF-H0WFA5-F1) retrieved from the AlphaFold Protein Structure Database [27], accessed via UniProtKB entry H0WFA5 [28]. Local sequence feature mapping was evaluated utilizing the UniProt Feature Viewer interface [28]. High-resolution 3D visualizations, selective residue recoloring, and structural layout adjustments were performed using UCSF ChimeraX software version 1.12 [29].

### Statistics

To calculate the p-values and evaluate the significance for the qPCR results, two-sample T-test was applied, assuming equal variances.

## Results and Discussion

### Buc does not interact with isolated *nos3* 3′UTR *in vivo*

As most Gp transcripts are known to be posttranscriptionally regulated via their 3′UTRs, we first hypothesized that Buc potentially interacts with the 3′UTR of *nos3*. We used zebrafish embryos for the expression of tagged Buc to study the potential interaction between Buc and *nos3* 3′UTR. We coinjected 1-cell embryos with either eGFP or *buc*-eGFP mRNA along with mCherry-*nos3* 3′UTR and mCherry-SV40 mRNAs (Figure 1A). mCherry-SV40 was used as a control for interaction specificity. At 3 hours post fertilization (hpf), we confirmed that the fluorescent proteins are properly translated (Figure 1C). Then, we lysed the embryos and performed GFP immunoprecipitation, followed by RT-qPCR for mCherry-*nos3* 3′UTR. We could not detect any significant association of *nos3* 3′UTR with Buc (Figure 1E). In this experiment, the injected RNA contained only the 3′UTR of *nos3*, but not the coding sequence (CDS) or the 5′UTR (Figure 1A). Also the primers used for the qPCR specifically targeted the injected RNAs, but not the endogenous RNAs (Figure 1D). Although most transcripts are regulated through their 3′UTRs, it is also possible that CDSs and/or 5′UTRs are involved in regulatory interactions with proteins.

**Figure 1.**
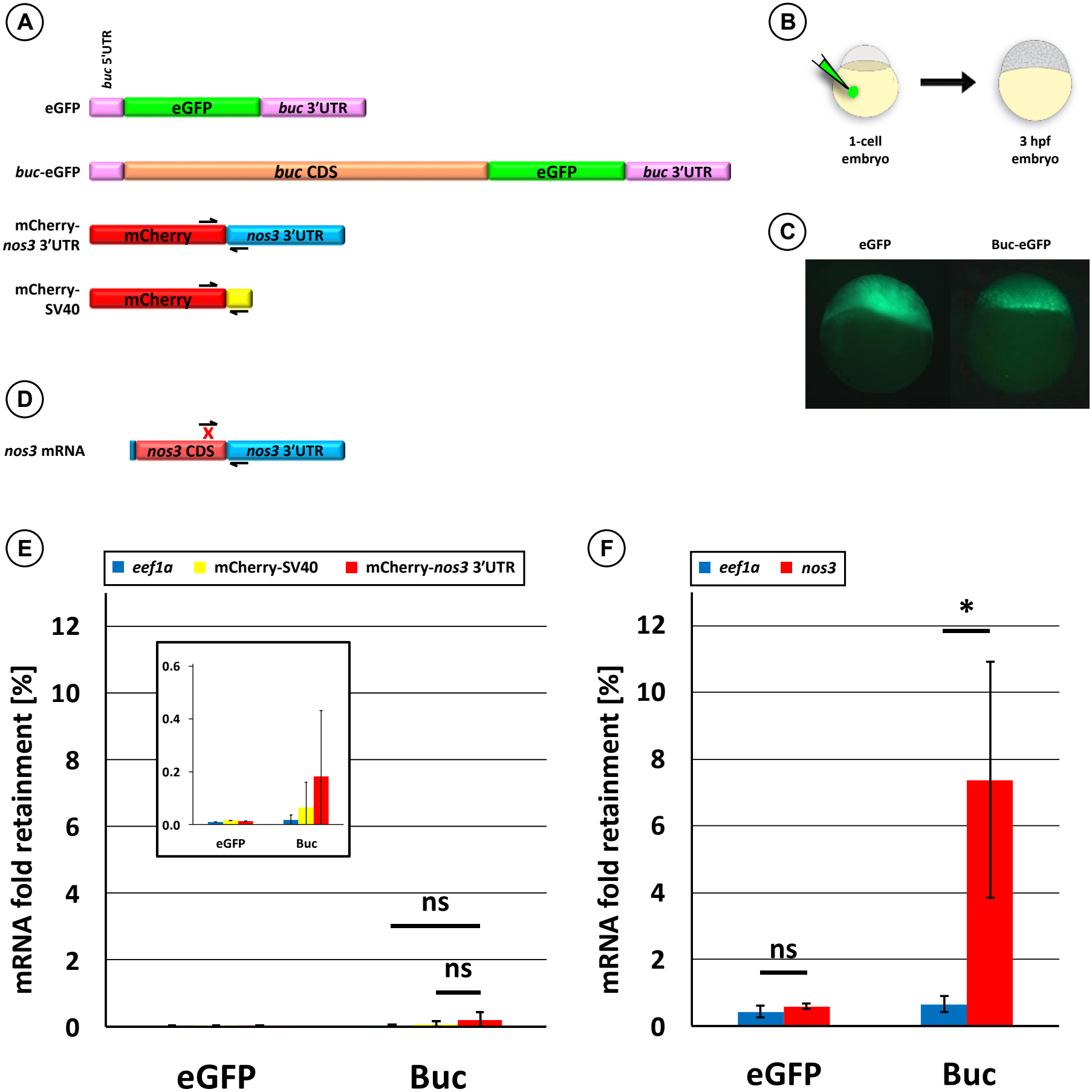
Buc interacts with *nos3* mRNA *in vivo*. (A) Schematic illustration for the constructs used for mRNA synthesis. The black arrows indicate the annealing sites of the primers (out of scale) used later for qPCR. (B) Schematic illustration for the injection assay (lateral view). (C) 3 hpf embryos (lateral view) injected with either eGFP or *buc*-eGFP mRNAs. Both proteins show proper expression. (D) Schematic illustration for *nos3* mRNA. Note that the forward primer used for amplifying mCherry-*nos3* 3′UTR mRNA does not anneal to the endogenous *nos3* mRNA. (E) RT-qPCR analysis of *eef1a* (blue), mCherry-SV40 (yellow) and mCherry-*nos3* 3′UTR (red) after GFP-pulldown of lysed 3 hpf embryos coinjected with either eGFP or *buc*-eGFP mRNA along with both mCherry-SV40 and mCherry-*nos3* 3′UTR mRNAs. (F) RT-qPCR analysis of *eef1a* (blue) and endogenous *nos3* mRNA (red) after GFP-pulldown of lysed 3 hpf embryos injected only with either eGFP or *buc*-eGFP mRNA. The y-axis in (E) and (F) indicates the fold retainment of mRNA pulled down in relation to the initial amounts detected in the inputs (before pulldown). Both graphs share an identical y-axis scale (0–12%) to allow direct quantitative comparison. The inset box in (E) shows a magnified view of the near-baseline region (y = 0–0.6%) to better visualize the low-retainment values. *eef1a* was used as a housekeeping transcript for normalization, while mCherry-SV40 was used in (E) as an additional negative control to verify interaction specificity with *nos3* 3′UTR. Test statistics: two-sample T-test, *P < 0.05, ns = non-significant. Error bars represent SD between 3 sets of replicates, each of ≈ 500 embryos.

### Buc interacts with *nos3* mRNA *in vivo*

To check for the interaction between Buc and the endogenous full length (FL) *nos3* mRNA, we injected only either eGFP or *buc*-eGFP mRNA. After pull down, we looked for the *nos3* mRNA by qPCR. The qPCR showed that the endogenous *nos3* mRNA is significantly and specifically pulled down by Buc (Figure 1F). This result shows that Buc interacts with *nos3* mRNA *in vivo*. However, based on the previous experiment, the interaction does not take place via the 3′UTR.

### Buc directly binds *nos3* mRNA in a cell-free system

To check whether this interaction is based on direct binding, we investigated the interaction by EMSA, a cell-free system, using recombinant Buc and labelled *nos3* transcripts. As the FL *nos3* mRNA is too large to show detectable band shifts in EMSA, we divided the molecule into two halves (Figure 2A); nt 1–527 (including the 5′UTR and the CDS) and nt 510–1125 (including the 3′UTR), and checked them separately for binding Buc. Buc caused shifts to the 5′-most 527 nt bands (Figure 2B), but not to the 3′UTR bands (Figure 2C), indicating that Buc directly binds the 5′-most 527 nt of *nos3* mRNA. This result indicates that Buc acts as an RBP.

**Figure 2.**
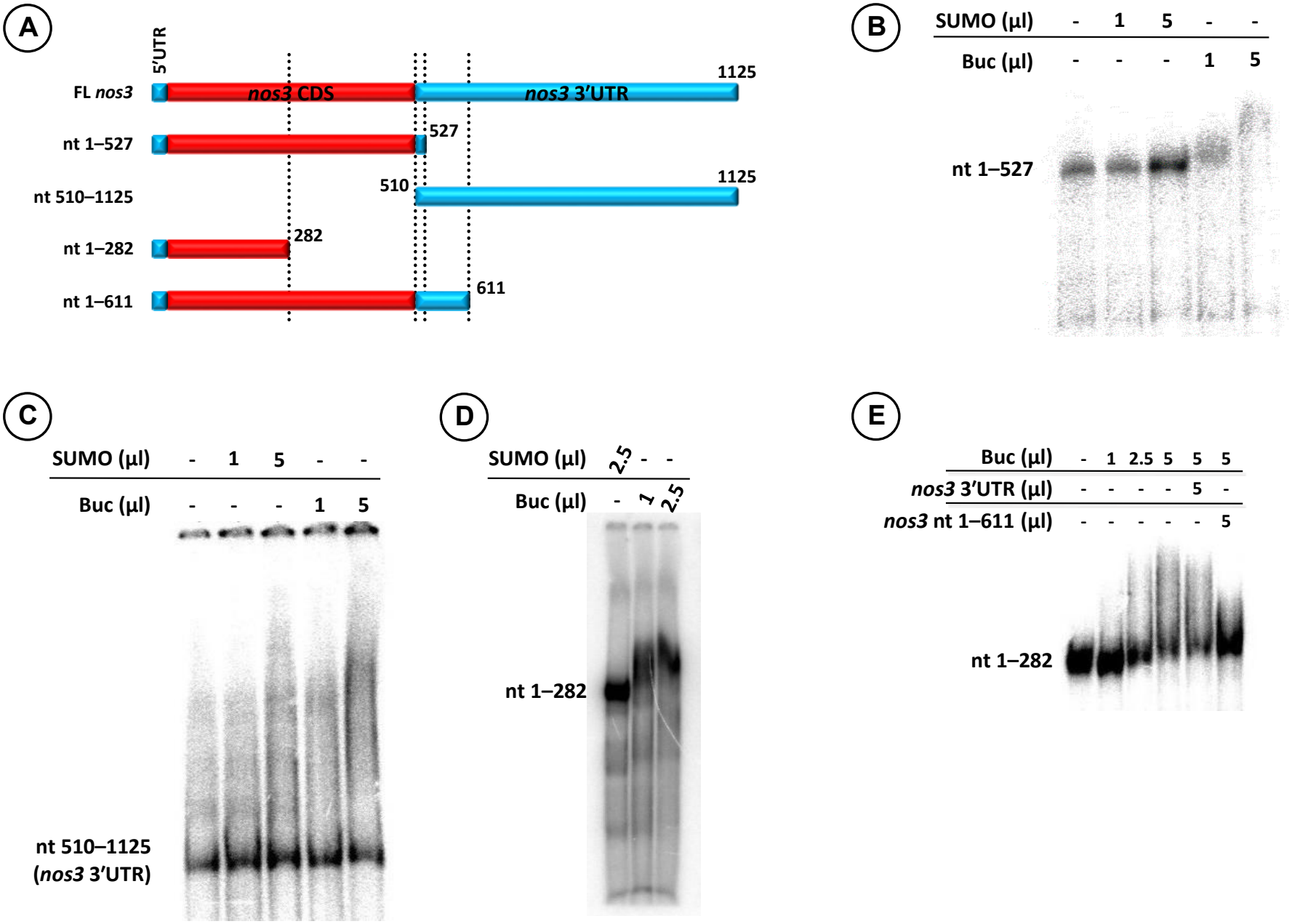
Buc directly binds *nos3* mRNA. (A) Schematic illustration for the designed different parts of *nos3* RNA, to be used for EMSA. Numbers indicate the nt of *nos3* mRNA. (B–D) EMSA for nt 1–527 (B), FL 3′UTR (nt 510– 1125) (C) or nt 1–282 (D) of *nos3* RNA using either SUMO-Buc or only SUMO as a negative control. Buc binds the first 282 nt of *nos3* mRNA independently of the 3′UTR. (E) EMSA for the first 282 nt of *nos3* RNA using SUMO-Buc either without competition, with the competition of non-labelled *nos3* 3′UTR (penultimate lane) or with the competition of non-labelled nt 1–611 of *nos3* (last lane). The nt 1–611 of *nos3* compete the first 282 nt for Buc, but the 3′UTR does not compete.

To refine the Buc-binding region in *nos3 mRNA*, we generated a labelled motif with the 5′-most 282 nt of *nos3*. The transcript with only the 5′-most 282 nt also showed a robust interaction with Buc (Figure 2D), indicating that the first 282 nt of *nos3* are sufficient to bind Buc. These results highlight the idea that the cis-regulatory elements of the Gp mRNAs are not restricted to their 3′UTRs. Whether the Buc-binding motif of *nos3* mRNA lies in the CDS or in the 5′UTR remains undetermined. Although the 5′UTR of *nos3* is relatively short to be involved in a specific binding (29 nt), it is still possible that Buc binds *nos3* mRNA via its 5′UTR. As an RBP, Buc potentially binds other RNAs than *nos3*. Further mapping of the exact Buc-binding motif in the *nos3* RNA would thus be helpful to align other RNA sequences for the identification of transcripts that contain similar motifs.

### The binding between Buc and *nos3* is specific and independent of the 3′UTR

To check for the specificity of this interaction, we used non-labelled transcripts containing either the complete 3′UTR or the 5′-most 611 nt of *nos3* (Figure 2A) and checked whether they compete the labelled RNA (nt 1–282) for its interaction with Buc. The 3′UTR did not show any competition, while the nt 1–611, which include the 5′-most 282 nt, competed for interacting with Buc (Figure 2E). This result shows that Buc does not bind random RNA molecules. It rather recognizes and binds specific nt sequences within *nos3* mRNA. Moreover, it confirms that the direct binding between Buc and *nos3* is independent of the 3′UTR. This result is consistent with our first *in vivo* Co-IP experiments, which did not support such an interaction (Figure 1E), since the injected mRNA in that experiment contained only the 3′UTR of *nos3*, but lacked the 5′UTR and the CDS. Moreover, for the qPCR in that experiment, we used primers specific only to amplify the injected mCherry-*nos3* 3′UTR (Figure 1A). So, even if the endogenous *nos3* mRNA was bound by Buc, our qPCR was not able to detect it (Figure 1D). Conversely, when we looked specifically for the endogenous *nos3* in our second set of Co-IP experiments, the qPCR detected the pulled-down *nos3* mRNA (Figure 1F).

In a previous study [30], we used the HEK-293 cell culture system to check the interaction between Buc and *nos3* 3′UTR and interpreted our results at that time as a preliminary evidence for an interaction between Buc and *nos3* 3′UTR. However, the Co-IP samples in that experiment were amplified by regular PCR and the bands were faint and not accurate enough to affirm and quantify the association of *nos3* 3′UTR in relation to the control RNA. Moreover, our follow up experiments on that system revealed that Buc and Oskar proteins do not seem to be properly translated in HEK-293 cells (data not shown). Accordingly, we concluded that the HEK-293 system seems not to be suitable to study the interactions of germ cell-specific proteins.

### RNA-binding domain of Buc lies in the region of aa 233–454

To map the domain of Buc that is responsible for binding *nos3*, we expressed and purified different truncations of recombinant Buc (Figure 3A). In EMSA, we checked if they interact with *nos3* RNA. Only the constructs containing the middle part of the protein (aa 233–454) bound the RNA (Figure 3B), indicating that the domain of Buc that is responsible for binding *nos3* lies in the region of aa 233–454. Although this result indicates that the middle part of Buc (aa 233–454) is essential for binding *nos3*, it still needs to be confirmed whether it is also sufficient for that interaction. Moreover, the exact RNA-binding domain (RBD) of Buc still needs to be mapped. Broadening the scope, the oocytes from *buc*-mutant females (*buc*^*p106*^), which lack the C-terminal 38 aa, cannot assemble Gp [15]. Because the C-terminus of Buc is positively charged with high content of lysine and arginine, it was usually thought that the C-terminal 38 aa are involved in an undiscovered essential interaction with Gp RNAs. Our results show that the C-terminal 38 aa of Buc are not required for binding *nos3*. However, we investigated only the interaction with *nos3*, but not with other Gp RNAs. It is still possible that Buc includes RBDs, other than the *nos3*-binding domain, for binding different RNAs. In that case, those other RNAs are not expected to show alignments or similarities with the Buc-binding motif in *nos3*.

**Figure 3.**
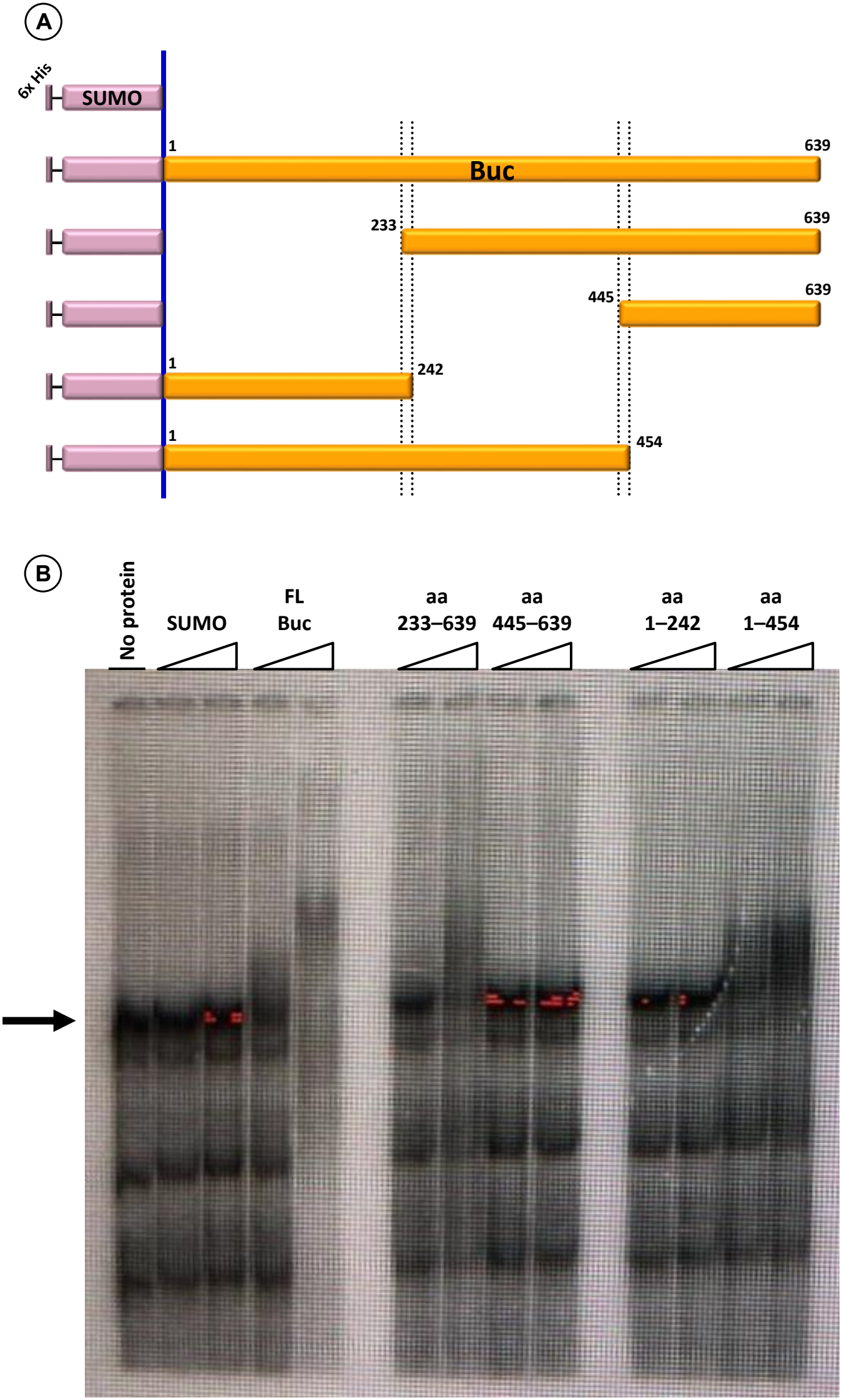
RNA-binding domain of Buc lies in the middle of the protein. (A) Schematic illustration for the designed different truncations of Buc, used for EMSA. Numbers indicate the aa residues of FL Buc. SUMO was used as a negative control, while 6xHis-tag was used for purifying the recombinant proteins. (B) EMSA for the first 282 nt of *nos3* RNA using different truncations of Buc. Right triangles indicate the increase in the amount of each protein used for the binding reaction (from 1 to 2.5 μL). The black arrow points to the main band of the labelled RNA. Only the proteins containing aa 233– 454 cause shifts to the RNA bands.

### Buc is an intrinsically disordered RBP

Buc has been shown to be a highly disordered protein [17], with no structural domains identified. Indeed, the 3D architecture of Buc on the AlphaFold Database shows very low confidence scores (pLDDT < 50) for the majority of the primary sequence (Figure 4A, B), yielding a highly extended, non-globular conformation (Figure 4B, D). This structural profile confirms that Buc lacks any known or predicted rigid structural domains and that it exists as an IDP with high conformational flexibility. Two functional amino acid sequences in Buc were recently determined experimentally (Figure 4F): the Vasa-binding motif (Buc-VBM), which is responsible for binding Vasa (aa 372–394) [21], and the localization domain (BucLoc), which controls anchoring Gp to the cleavage furrows during early embryonic divisions (aa 11–88) [31]. However, their 3D structures could be neither experimentally detected nor computationally predicted and accordingly, their mechanisms of action are still ambiguous. By introducing Buc as a novel RBP, our results beg questions not only regarding the molecular binding mechanism, but also regarding the consequences of this interaction on the physical properties of the protein itself.

**Figure 4.**
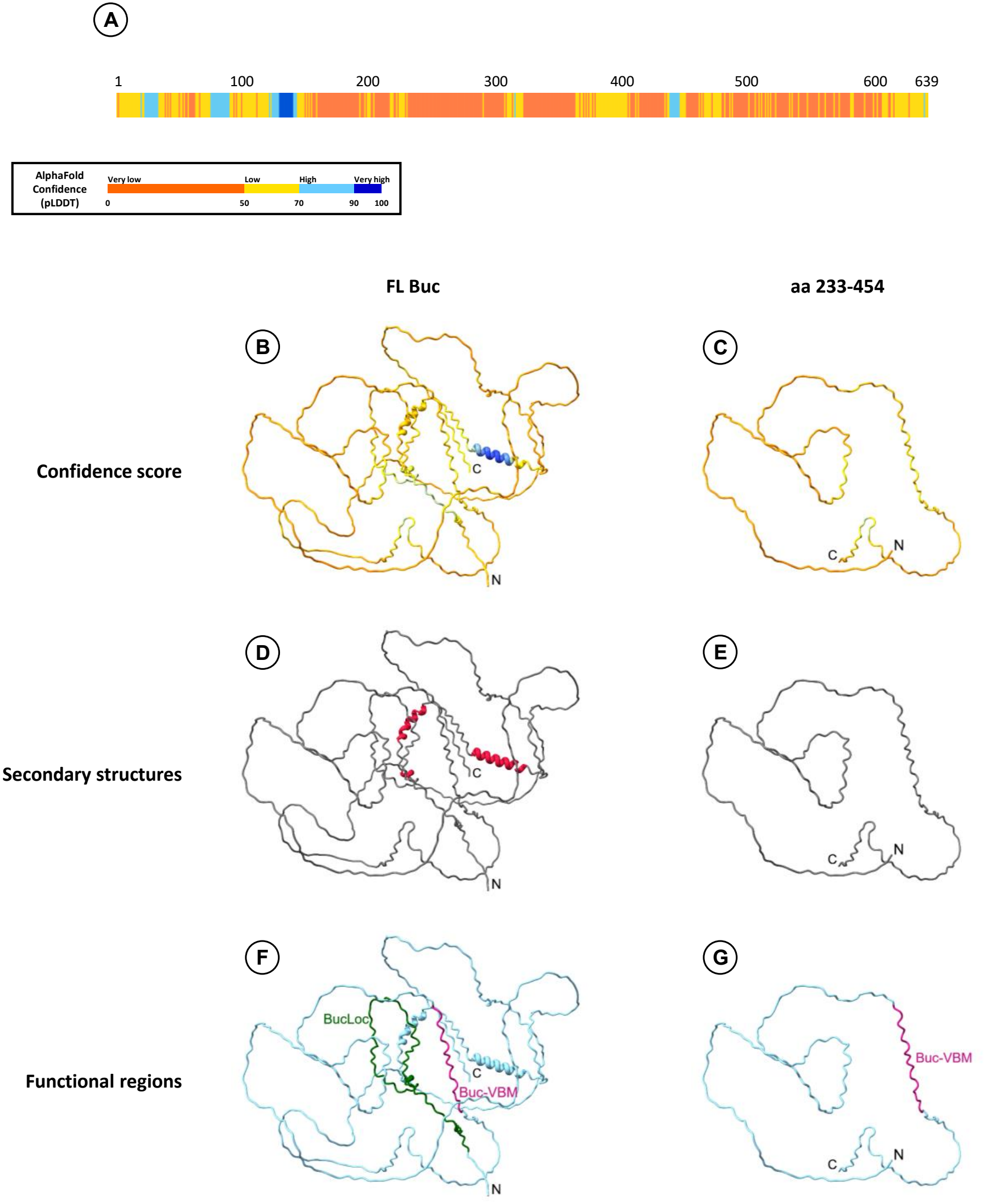
Buc lacks any known or predicted rigid structural domains. (A) Linear sequence feature map adapted from the UniProt Feature Viewer interface for Buc (Model ID: AF-H0WFA5-F1), confirming an absence of standard globular functional domains within the default Domains & Sites tracks across the amino acid timeline, outside of a single localized motif at aa 126–140. The color key corresponds strictly to AlphaFold’s per-residue confidence score (pLDDT): dark blue (pLDDT > 90, very high confidence), light blue (70 < pLDDT < 90, confident), yellow (50 < pLDDT < 70, low confidence), and orange (pLDDT< 50, very low confidence/intrinsically disordered). (B–G) Structural model for the predicted 3D ribbon structure of either FL Buc (B, D, F) or only aa 233–454 (C, E, G), retrieved from the AlphaFold Protein Structure Database via UniProt and rendered in UCSF ChimeraX at the exact same scale and spatial orientation. The ribbon structure is colored either by pLDDT (B, C), by secondary structure elements (charcoal: unstructured coils, crimson: α-helices, no β-sheets) (D, E) or by lab-determined functional sequences (sky blue: unannotated baseline, green: BucLoc, magenta: Buc-VBM) (F, G).

The amino acid sequence of Buc aa 233–454 does not show homology to known functional domains, particularly not to any canonical RBDs (Figure 4C, E). As it was already shown that a plethora of RBPs do not contain canonical RBDs (enigmRBPs) [32,33] and that many of their RNA-binding sites were mapped to intrinsically disordered regions, it is highly possible that the RNA-binding activity of Buc works in a similar way. Indeed, the binding between Buc and RNAs looks now the most potential key action, controlling the assembly of Gp during oogenesis. The phase separation behavior of many prion-like RBPs were shown to be regulated upon binding RNAs [34–36], leading these proteins to switch between their liquid and aggregated states. It is highly possible that binding RNAs promotes the phase separation activity of Buc, which without binding RNAs stays in a soluble non-aggregated form. Investigating this potential scenario could provide valuable data and realistic imaginations about the biochemical mechanism, by which Buc performs its function(s).

### Consequences of the binding on the fate of *nos3*

*nos3* mRNA is specifically stabilized in germ cells, while degraded in the soma. This specific stabilization was shown to be controlled by the Dead-end protein [37], which binds specific cis-elements within the 3′UTR of *nos3* only in germ cells, and accordingly protects the transcript from being attacked by miR-430 in germ cells. Hence, the specific stabilization of *nos3* mRNA in germ cells is a direct consequence of a 3′UTR-dependent interaction. As our results show that Buc binds *nos3* independently of its 3′UTR, this interaction thus has potential consequence(s) on the transcript other than controlling its specific stabilization in germ cells, which is 3′UTR-dependent. Although *nos3* mRNA already exists during oogenesis and early embryogenesis, it is not translated until the primordial germ cells are specified in the developing embryos [38–40]. The *nanos* homolog in *Xenopus, Xcat2*, is also translationally repressed during oogenesis, and its translation repression was shown to be independent of its 3′UTR [41]. Since the binding between Buc and *nos3* is also independent of the 3′UTR, this interaction might actually be responsible for the translation repression of *nos3*. This hypothesis merits further investigation.

### Conclusion

Our results provide solid evidences for a direct and specific binding between Buc and *nos3* mRNA. These findings introduce Buc as a novel RBP, despite being an IDP with no canonical RBDs. Contrary to expectations, the detected interaction showed independence of the 3′UTR of *nos3*. This rules out the possibility that the detected interaction is necessary for the specific stabilization of *nos3* in germ cells. Mapping the exact RBD of Buc and the binding motif of *nos3* mRNA will be crucial for unraveling the underlying mechanism of this interaction and its consequences, both on the fate of the transcript and on the protein physical properties, which control Gp assembly and disassembly.

## Acknowledgements

The authors are thankful to Dr. Achim Dickmanns (Department of Molecular Structural Biology, Georg-August University, Göttingen) for generously providing the departmental facilities and resources required to complete the biochemical analysis and for reviewing an earlier draft of the manuscript. Data from the doctoral thesis of HK, Georg-August University, Göttingen, 2023 are presented in this article.

## Author Contributions

HK Conceptualization, Data curation, Formal analysis, Investigation, Methodology, Software, Validation, Visualization, Writing – original draft, Writing – review & editing.

RD Conceptualization, Methodology, Project administration, Resources, Supervision, Validation, Visualization, Writing – review & editing.

EAW Conceptualization, Methodology, Project administration, Resources, Supervision, Writing – review & editing.

RR Conceptualization, Data curation, Formal analysis, Investigation, Methodology, Software, Supervision, Validation, Writing – review & editing.

All authors read and approved the final version of the manuscript.

## Ethics Approval

Zebrafish were maintained as described [22] in compliance with the institutional regulations of Georg-August University, Göttingen, Germany, and the EUFishBioMed/FELASA recommendations for zebrafish housing and husbandry. All animal experiments were conducted in accordance with EU Directive 2010/63/EU and were approved by the Lower Saxony State Office for Consumer Protection and Food Safety (LAVES; approval number: AZ 14/1681).

## Data Availability

The data supporting the findings of this study are available from the first author upon reasonable request.

